# Reconstructing the global spread of human parechoviruses from integrated bulk sequence and metagenomic samples

**DOI:** 10.64898/2026.12.15.774218

**Authors:** Hugo G. Castelán-Sánchez, Lambodhar Damodaran, Art Poon

## Abstract

Parechovirus A (PeV-A) viruses cause a wide range of mild respiratory and gastrointestinal illnesses in children, but can also cause severe disease in some individuals. The global distribution and evolutionary history of the major PeV-A genotypes have not yet been fully characterized. We analyzed 1,695 VP1 nucleotide sequences from publicly available datasets, including 75 new sequences reconstructed from metagenomic datasets in the Sequence Read Archive (SRA). Sequences derived from metagenomic samples were distributed throughout the phylogeny and expanded the global distribution of samples, including six new countries. From these data, we inferred time-calibrated phylogenies for genotypes PeV-A1 and PeV-A3 and traced their spread between geographic regions using Bayesian discrete-trait phylogeography. We also used Bayesian stochastic search variable selection (BSSVS) to assess the support for migration rate parameters, followed by sampling-adjusted Bayes factors from tip-state randomization. The 95% highest posterior densities for the time to the most recent common ancestor were 1965 − 1981 for PeV-A1 and 1971 − 1983 for PeV-A3. Europe was the most probable ancestral region for both genotypes; BSSVS identified strong support for a Europe → East Asia → North America migration route for PeV-A1, and Europe → East-Asia and Europe → North America routes for PeV-A3. After adjusting for sampling imbalance, however, only East Asia → North America retained support for PeV-A1, and Europe → North America for PeV-A3. These results indicate that our understanding of the global spread of PeV-A remains limited by the uneven distribution of samples, which can be addressed by expanding support for molecular surveillance programs and retrospective studies in under-represented countries.

**Impact Statement:** Human parechoviruses (PeVs) cause respiratory, gastrointestinal, and central nervous system infections, primarily in infants and young children. Although PeVs are distributed worldwide, their evolutionary history is poorly understood due to uneven genomic surveillance. Here, we analyzed 1,695 VP1 sequences, including 75 new sequences reconstructed from publicly available metagenomic data, to study the genetic diversity and geographic spread of PeVs. Our Bayesian phylogeographic analyses of PeV-A1 and PeV-A3 revealed several supported geographic transitions, some of which lost support when re-evaluated under a null model with random allocation of samples to locations. Our study highlights how global disparities in sample collection and sequencing can affect the reconstruction of viral spread, and underscores the value of sampling-aware phylogeographic approaches. We also identify gaps in the current geographic distribution of PeV sequences, which could guide future genomic surveillance of PeVs.

## Introduction

Parechoviruses (PeVs) are a genus of icosahedral non-enveloped viruses in the Picornaviridae family. PeVs have a single-stranded RNA genome about 7,300 to 7,500 nucleotides in length, encoding a single open reading frame that is translated into a polyprotein [1]. This genus comprises six species (labeled A to F) that infect a diversity of vertebrate host species including mammals and birds [2]. Parechovirus A (PeV-A; recently renamed *Parechovirus ahumpari*) is the only Parechovirus species infecting humans, and has been associated with pediatric disease outbreaks in several parts of the world [1, 3]. PeV-A was first isolated in 1956 in the U.S. from children with diarrhea. These isolates were originally named echovirus 22 (Harris strain) and echovirus 23 (Williamson strain) and assigned to the genus Enterovirus. In 1996, they were reclassified as belonging to a new Parechovirus genus based on their genomic distinctiveness from enteroviruses, eventually representing the first two genotypes for the PeV-A species (now labeled PeV-A1 and -A2, respectively) [4]. Like enteroviruses [5], species and genotypes of parechoviruses have predominantly been defined by their divergence in the gene sequence encoding the VP1 capsid protein, which is the primary antigenic determinant for the virus [6]. Currently, a total of 19 PeV-A genotypes have been defined [7].

Parechovirus A infections can affect people of all ages with a wide variety of symptoms, but disproportionately cause severe illness in newborns and young infants [8–11]. There is substantial variability in the pathogenesis among PeV-A genotypes. For example, PeV-A1 and PeV-A2 genotypes are associated with mild disease, with primarily gastrointestinal or respiratory symptoms [12], although PeV-A1 can also be associated with Reye’s syndrome [13], encephalitis [14], and necrotizing enterocolitis [15, 16]. On the other hand, PeV-A3 is generally associated with more severe disease, including transient paralysis, sepsis, and central nervous system involvement in newborns [17, 18]. Globally, PeV-A1 and -A3 are the most prevalent genotypes. In a recent meta-analysis of 41 studies analyzing fecal samples from pediatric patients, these genotypes were associated with 56% and 8% of infections in children with gastroenteritis, respectively [19]. Both genotypes were observed to have a worldwide distribution, although PeV-A3 was relatively higher (∼30%) in prevalence in Western Europe (Spain, Germany) and Ethiopia.

Partial or complete sequencing of the VP1 gene continues to provide the most widely used molecular marker for epidemiological tracking and genotype assignment of PeV-A infections [20–22]. The VP1 gene region exhibits relatively high genetic variability, with an average rate of about 2.5×10^−3^ nucleotide substitutions per site per year [23]. Over the last two decades, expanding access to high-throughput sequencing technologies has driven an enormous proliferation in the number of PeV sequences in public databases. Nevertheless, our understanding of the global spread and evolution of PeV-A remains incomplete. Recent phylogenetic studies of PeV-A have focused on sequences collected from specific regions, countries, or healthcare settings, *e.g.*, [21, 24, 25]. While these studies can provide localized and actionable epidemiological insights, analyses at a global scope are needed to understand the historical emergence, dispersal, and diversification of PeV-A genotypes.

In this study, we characterized the genetic diversity and geographic distribution of human parechoviruses using a global dataset of 1,695 VP1 sequences, comprising 1,620 sequences retrieved from GenBank and 75 sequences reconstructed from publicly available metagenomic datasets [26]. We investigated the evolutionary relationships among PeV-A genotypes and reconstructed the evolutionary timescale and geographic dispersal of PeV-A1 and PeV-A3, the two most extensively sampled genotypes. We also compared conventional and sampling-adjusted Bayes factors to assess the sensitivity of inferred geographic transitions to uneven sampling.

## Methods

### Data collection

We retrieved all nucleotide sequences from the NCBI GenBank nucleotide database using the taxonomic ID 1803956 (Parechovirus A), resulting in 7,483 records (accessed February 11, 2026). Next, we re-ran the same query with a minimum sequence length of 5,000 nucleotides. This second query returned 589 records for partial or complete viral genomes. We used Biopython [27] to parse these GenBank records and extract the nucleotide sequence intervals associated with mature peptide (‘mat_peptide’) annotations. These sequences were labeled by gene product (*e.g.*, VP0, VP3, VP1) and converted into a reference BLAST database. Subsequently, we ran a local BLASTN search (version 2.12) of all 7,483 parechovirus A sequences from the unfiltered search against this reference database, retaining hits to any VP1 reference sequence with a minimum 70% nucleotide identity, an alignment length of at least 50% of the reference sequence, and an E-value below 10^−20^. VP1 sequences were extracted from the original query sequences based on the coordinates of the first alignment in the BLAST results that fulfilled the above criteria. Any sequences that aligned to the reverse strand were reverse-complemented, and all sequences were trimmed to exclude partial codons. Fragments shorter than 90 nucleotides were excluded from further analysis. After applying these filtering criteria, we retained 1,620 VP1 sequences from the 7,483 PeV-A nucleotide records initially retrieved from GenBank. The retained sequences were labeled with their accession number, species, genotype, geographical region, and year of sample collection, when available. Finally, each sequence was appended to a multiple alignment of the reference VP1 sequences previously generated with MAFFT (v7.526 [28]) using the ‘addfragments’ option.

To identify potentially unrecognized parechovirus A (PeV-A) VP1 sequences, we queried the Serratus Explorer RdRp Search database [26] for metagenomic samples in the NCBI Sequence Read Archive (SRA) containing reads with sufficient homology to known PeV-A RNA-dependent RNA polymerase (RdRp) protein sequences. Specifically, we queried the database for matches to RdRp sequences associated with human parechovirus 5 (PeV-A5, AOT85835), parechovirus A genotype 8 (PeV-A8, QCY50221), and human parechovirus 17 (PeV-A17, AOT85826); these were the only options associated with PeV-A at the time of our analysis. We required a minimum amino acid sequence identity of 90% [29] and a minimum coverage score of 60 [26]. The coverage score is a heuristic measure that accounts for the number of aligned reads and their distribution across the reference sequence, with higher scores generally indicating a greater potential for recovering RdRp sequences. Next, we used the SRA accession numbers retrieved from the Serratus Explorer queries to download the corresponding raw sequencing reads from the SRA. Each set of paired FASTQ files was merged and trimmed of low-quality (<20) terminal base calls and adapter sequences using fastp v0.24.0 [30]. Reads shorter than 50 nucleotides or with more than five ambiguous base calls (Ns) after trimming were discarded.

Trimmed reads were mapped to a reference index of *n* = 589 partial and complete PeV-A genomes using minimap2 v2.26 [31]. The SAM output stream was piped to samtools v1.19.2 [32] to exclude unmapped reads, and the most prevalent reference name was used to extract the corresponding genome sequence. We used BWA-MEM v0.7.17 [33] to remap the trimmed reads to a sample-specific index constructed from the selected reference genome. The number of mapped reads, genome coverage, and average read depth were calculated from the BWA-MEM BAM output using samtools. Datasets with a mean depth below 20× or coverage below 70% of the complete PeV-A reference genome were excluded from further processing. Variant calls and a consensus sequence were generated from the BAM output using BCFtools v1.19 [34]. The region encoding VP1 was extracted from the resulting consensus sequence using the same BLAST workflow described in the preceding section.

### Phylogenetic analysis

VP1 gene sequences derived from GenBank records and SRA datasets were combined into a single multiple sequence alignment using MAFFT. A maximum likelihood (ML) phylogenetic tree was reconstructed from the alignment using FastTree (v2.1.11, compiled for double precision) [35]. The tree was manually partitioned into clades based on the distribution of genotype annotations among tips, and the resulting clades were used to separate the VP1 sequence alignment into genotype-specific subsets. We reconstructed new ML trees for the genotypes PeV-A1 and -A3. Next, we evaluated support for a molecular clock for each tree using TempEst [36], which performs a linear regression of the root-to-tip genetic divergence on sampling times. Sequences with a divergence exceeding four interquartile ranges from the expectation were excluded from further analysis as outliers.

We used the discrete-trait model implemented in BEAST v10.5.0 [37] to carry out a phylogeographic reconstruction of ancestral locations and migration patterns from these data. To reduce the over-representation of specific locations and improve the convergence of Bayesian chain samples, we sub-sampled a maximum of 10 sequences at random without replacement for every combination of country and year of sample collection [38]. Next, sampling location metadata were mapped from countries to a smaller number of broader geographic regions to reduce the number of model parameters. Based on the observed distribution of countries, PeV-A1 sequences were mapped to East Asia, Southeast Asia, Europe and North America; and PeV-A3 sequences were mapped to Europe, East Asia, North America, South Asia and Africa. Sampling dates were specified in decimal years.

We used a general time-reversible (GTR [39]) nucleotide substitution model with rate variation among sites approximated by a discretized gamma distribution with four rate categories. A relaxed molecular clock was implemented by an uncorrelated lognormal model (UCLN) [40], using a lognormal prior with a mean of 2.87 × 10^−3^ substitutions/site/year for the UCLN mean, based on previous estimates [23]. We used a Bayesian skyline coalescent tree prior with three groups [41].

Based on preliminary results, our data did not support additional groups in the skyline model, *i.e.*, group sizes would intermittently collapse to zero in the chain sample.

For each genotype, five independent Markov chain Monte Carlo (MCMC) analyses were run for 10^8^ states, sampling every 10^4^ states and discarding the first 10% of each chain as burn-in. Convergence and mixing were assessed using effective sample sizes (ESS) and manual inspection of traces in Tracer [42]. Sufficient convergence was obtained for all five replicate chain samples for the PeV-A1 dataset. For PeV-A3, we observed poor mixing with respect to root height, with chains spending about 5% of the time exploring the right tail of the distribution. To ameliorate this sampling issue, we combined all five chains for this genotype to obtain a root height ESS of 260. Maximum clade credibility (MCC) trees were generated using TreeAnnotator from 2,000 post-burn-in trees pooled across chains, with common-ancestor node heights.

### Migration rate analysis

To estimate geographic transition rates while accounting for phylogenetic uncertainty, we used an empirical distribution of 100 time-calibrated trees sampled at evenly spaced intervals from the pooled post-burn-in posterior trees of the initial BEAST analyses. Tips belonging to geographic regions represented by two or fewer sequences were pruned from the sampled trees. The empirical tree distribution was implemented using empiricalTreeDistributionModel, with empiricalTreeDistributionOperator allowing the MCMC to sample among the 100 trees. This approach incorporated uncertainty in phylogenetic topology and node ages without jointly re-estimating the sequence-based phylogeny and geographic transition rates.

Migration among geographic regions was modeled using a continuous-time Markov chain (CTMC) with an asymmetric transition-rate matrix. Bayesian stochastic search variable selection (BSSVS) [43] was used to estimate posterior inclusion probabilities for non-zero migration rates. A Poisson prior with *K* − 1 parameters was specified for the number of nonzero migration rates, where *K* denotes the number of geographic regions retained in the analysis. For Bayes factor calculations, the prior inclusion probability was calculated as *q* = (log(2) + *K* − 1)/[*K* (*K* − 1)], following the parameterization used by spreaD3r [44]. For each genotype, three independent MCMC chains of 5 × 10^7^ states were run for the empirical-tree BSSVS analysis, sampling every 10^4^ states and discarding the first 10% of each chain as burn-in. Convergence and mixing were assessed using ESS. For each ordered region pair *i* → *j*, the posterior probability that the corresponding migration rate was included in the model, *p_i_*_→_*_j_*, was estimated as the posterior mean of the BSSVS indicator for that pair.

Standard Bayes factor (BF) support was calculated as the ratio of posterior to prior inclusion odds [43, 44]:

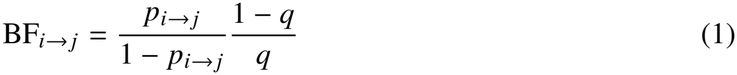

BFs were interpreted using the Kass–Raftery thresholds [45]: BF ≥ 3 (positive), BF ≥ 20 (strong), and BF ≥ 150 (very strong). Indicator inclusion probabilities, posterior migration-rate estimates, and BFs were summarized using spreaD3r [44], which extracts the Poisson prior parameters directly from the corresponding BEAST XML file. When a migration-rate indicator was included in every retained posterior sample, its estimated inclusion probability was *p* = 1. To account for the finite resolution of the posterior sample, the maximum reported BF was calculated as:

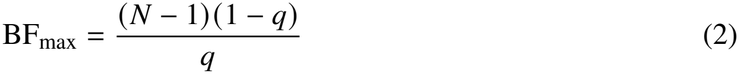

where *N* denotes the number of pooled post-burn-in samples. Values at this ceiling were treated as resolution-limited estimates rather than precisely estimated BF magnitudes.

Heterogeneity in geographic sampling can influence support for migration rates in discrete-trait phylogeographic analyses. To assess the sensitivity of BSSVS support to this heterogeneity, we calculated sampling-adjusted Bayes factors (BF_adj_) using tip-state-swap randomization [46]. The discrete-trait analysis was repeated over the same empirical distribution of 100 trees, while geographic states were permuted among terminal sequences during MCMC using tipStateSwapOperator. The asymmetric CTMC, BSSVS indicators, trait clock, and Poisson prior were identical to those used in the standard analysis. Again, three independent MCMC chains of 5 × 10^7^ states were run for each genotype, sampling every 10^4^ states and discarding the first 10% of each chain as burn-in. The swap-operator weight was configured to achieve an expected permutation of at least 95% of tip states between consecutive posterior samples, following [46]. Operator weights of 0.886 and 1.672 were used for PeV-A1 and PeV-A3, respectively. The resulting analysis provided an empirical null distribution of BSSVS indicator inclusion probabilities against which support from the observed geographic assignments was evaluated.

Sampling-adjusted support was calculated by comparing posterior inclusion odds under the observed geographic assignments with those obtained under randomized tip locations:

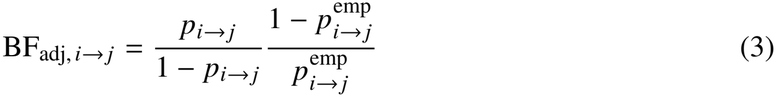

where 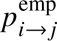 denotes the posterior indicator inclusion probability under tip-state randomization. Probabilities equal to zero or one were bounded at 1/*N* and (*N* − 1)/*N*, respectively, to avoid undefined odds. Following the sampling-adjusted BF framework [46], adjusted support was classified using the same numerical thresholds as standard BFs. When the observed and randomized inclusion probabilities reached the same numerical boundary, BF_adj_ approached one, indicating no additional support relative to the randomized-tip null model.

## Results

### Global distribution of PeV-A genotypes

To analyze the global distribution of parechovirus A (PeV-A, Figure 1A), we collected a dataset of 1,620 published PeV-A VP1 sequences from NCBI GenBank. Nearly all sequences were sampled from human subjects (*n* = 167 blood serum, *n* = 147 cerebrospinal fluid, *n* = 353 faecal, *n* = 45 nasopharyngeal, *n* = 905 unspecified), except for one sample derived from cell culture, and two others from non-human primates. In addition, we used the Serratus platform to identify 143 metagenomic datasets in the NCBI SRA database that potentially contained reads derived from parechovirus A genomes. These datasets were generally derived from studies of human gut microbiota from fecal samples, predominantly from children, *e.g.*, [47, 48]. VP1 sequences were successfully reconstructed from 114 (80%) of these datasets by mapping reads to an indexed reference PeV-A genome. Sample metadata associated with these datasets are summarized in Supplementary Table S1. Of these reconstructed sequences, 37 were excluded due to inadequate coverage of the VP1 gene sequence or an excessive number of nucleotide mixtures. Two more sequences were excluded because they were both derived from an artificial mixture of known viruses for benchmarking metagenomic workflows (NIBSC viral multiplex reference 11/242-001). The resulting sequence reconstructions were identical. The most similar BLAST hit to this sequence was derived from PeV-A3 (MF797925.1), with 98.3% identity and 100% query coverage, which matches the reported genotype of the cell-cultured PeV-A3 strain in the reference mixture [49]. This result implies that our reconstructions of PeV-A sequences from metagenomic samples were sufficiently accurate to assign genotypes at a minimum. Unfortunately, there was no published sequence associated with the laboratory PeV-A3 strain for direct comparison to the reconstructed sequence.

**Figure 1:**
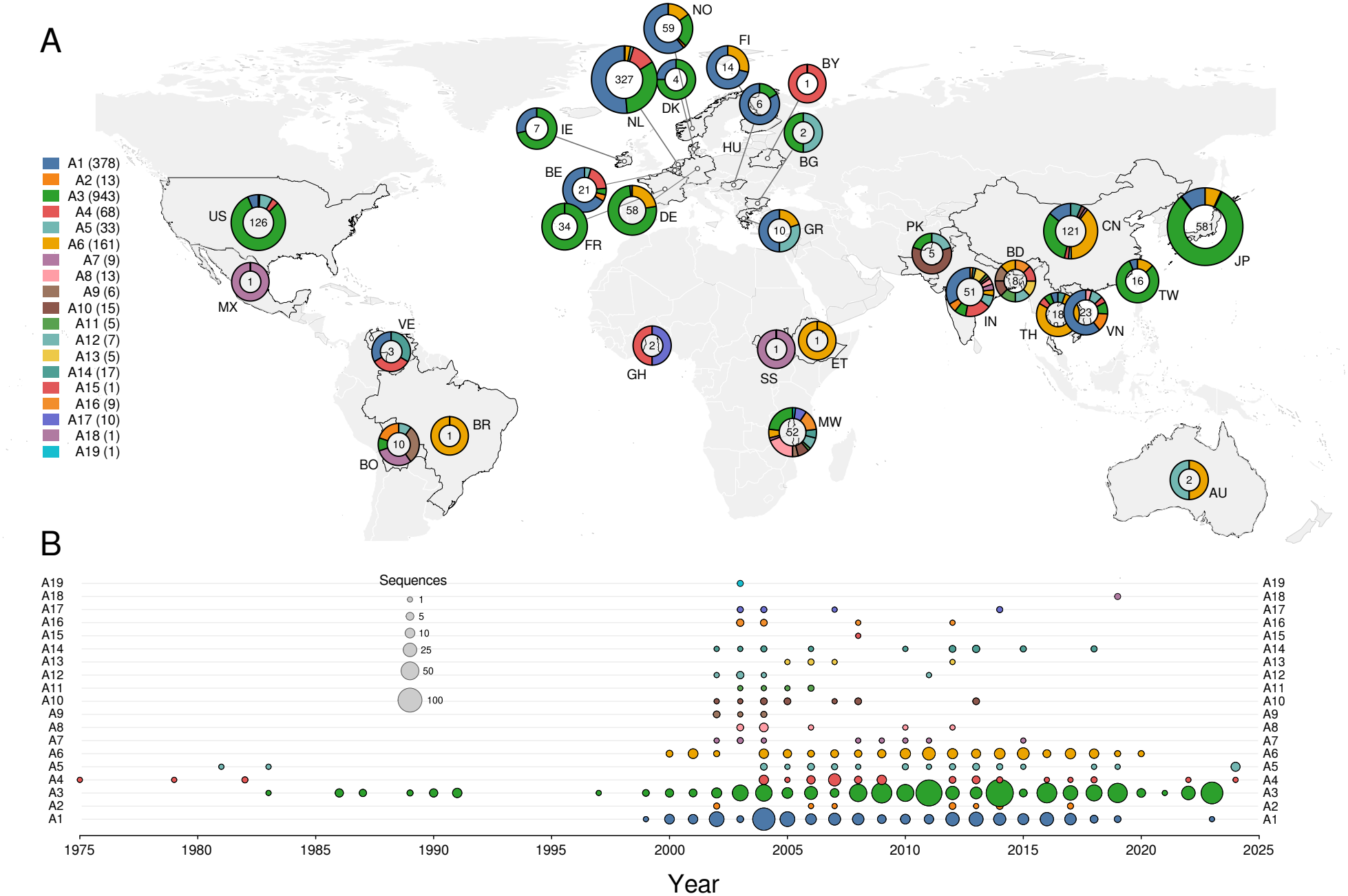
Global overview of the Parechovirus A (PeV-A) VP1 dataset. (A) Geographic distribution of PeV-A VP1 sequences. Genotype composition in each country (identified by two-letter code) is represented by ring plots, with ring size proportional to the number of sequences and sectors representing genotype frequencies (see inset colour legend). (B) Temporal distribution of PeV-A VP1 sequences by country. Bubble size indicates the number of sequences sampled in each country and year.

The remaining *n* = 75 VP1 sequences reconstructed from metagenomic samples were collected from 13 countries, with Vietnam (30.7%), Belgium (28.0%) and the United States (12.0%) being the most represented (Table 1). Although metagenome-derived sequences represented only 4.4% of the combined dataset, their inclusion increased the number of represented countries from 33 to 39, corresponding to an 18.2% increase in geographic coverage. Notably, neither Belgium nor Vietnam were represented among any of the *n* = 1, 620 sequences obtained from GenBank; Estonia, Mexico, Cameroon, and Singapore were also novel locations. Overall, the country of sample collection was specified for 1,693 sequences, *i.e.*, only two sequences were unannotated. Sequences were not evenly distributed across the 39 countries represented in this dataset. Approximately 73.3% of all sequences originated from the five most heavily represented countries. For instance, Japan (*n* = 581; 34.3%) and the Netherlands (*n* = 327; 19.3%) together accounted for 53.6% of the dataset. The number of samples was also highly heterogeneous over time (Figure 1B), with 97.7% of sequences with available sampling years collected from 2000 onwards. This shift in sampling intensity coincides with the discovery of PeV-A genotypes other than A1 and A2 from 2004 onwards [6].

**Table 1:** Summary of PeV-A genotype assignments and countries of sample collection for VP1 sequences reconstructed from metagenomic datasets. Countries with only one sample (Bangladesh, Cameroon, Mexico, Taiwan, United Kingdom, Venezuela and unspecified) were assigned to the ‘other’ category. Genotypes assigned to the ‘other’ category were A6, A7, A8 and A14.

|  | Genotype |  |  |  |  |  |  |
| Country | A1 | A2 | A3 | A4 | A5 | Other | Totals |
|---|---|---|---|---|---|---|---|
| Vietnam | 14 | 3 | 2 | 1 | 2 | 1 | 23 |
| Belgium | 14 | 1 | 1 | 4 | 1 |  | 21 |
| United States | 8 |  | 1 |  |  |  | 9 |
| Finland | 7 |  |  |  |  |  | 7 |
| China | 4 |  |  |  |  |  | 4 |
| Singapore | 2 |  |  |  |  |  | 2 |
| Estonia | 2 |  |  |  |  |  | 2 |
| Other | 2 |  | 2 |  |  | 3 | 6 |
| Totals | 53 | 4 | 6 | 5 | 3 | 4 | 75 |

### Phylogenetic relationships

We reconstructed a maximum-likelihood phylogeny relating 1,695 PeV-A VP1 sequences to examine the evolutionary relationships among genotypes (Figure 2). This phylogeny comprised distinct clades associated with different PeV-A genotypes (Supplementary Fig. S1), with high SH-like branch support values (mean 0.98, range 0.84 to 1.0) supporting their separation; the lowest branch support was associated with genotype A10. The largest clades corresponded to genotypes PeV-A3 (*n* = 946), A1 (*n* = 378), and A6 (*n* = 161), whereas the remaining genotypes were represented by substantially fewer sequences (Supplementary Fig. S1). Clade memberships were used to classify 136 GenBank sequences lacking genotype annotations (imputed genotypes), and 7 other annotated sequences were re-classified to other genotypes (Supplementary Table S2). The relative frequencies of imputed genotypes were significantly correlated with the frequencies of genotype annotations (Spearman’s *ρ* = 0.82, *P* = 5.0 × 10^−5^).

**Figure 2:**
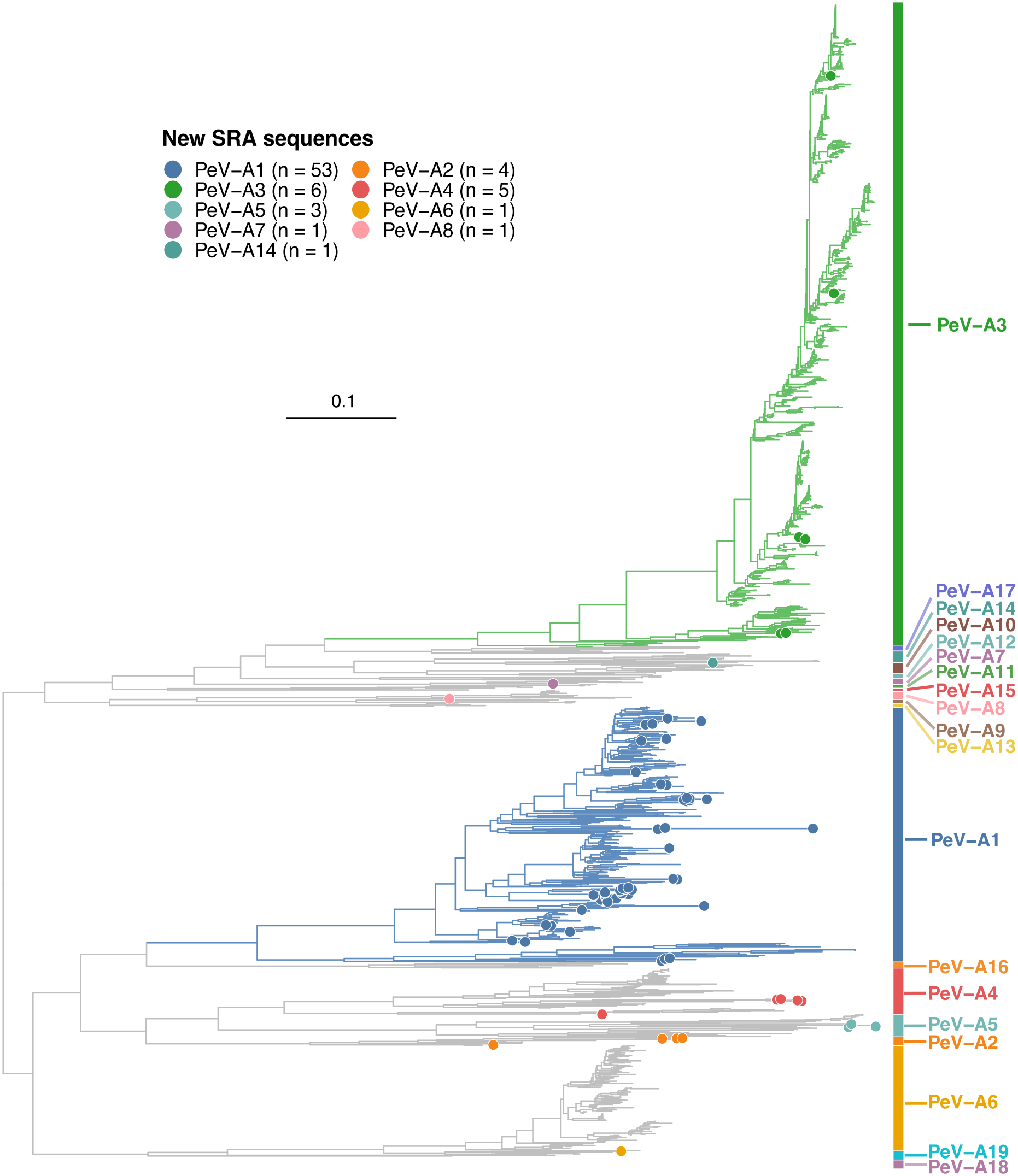
Maximum likelihood phylogeny inferred from *n* = 1,695 Parechovirus A VP1 nucleotide sequences and midpoint rooted. Solid circles at tips correspond to VP1 sequences reconstructed from metagenomic samples in the NCBI SRA database, coloured with respect to their assigned PeV-A genotypes (see inset legend). Some circles were translated to the left or right to mitigate overlaps. Coloured vertical bars approximately indicate the locations of different PeV-A genotypes in the tree; in addition, the branches associated with the two most prevalent genotypes (A1 and A3) are also coloured.

We observed several long internal branches separating subtrees within the A3 clade (Supplementary Figure S1). For example, one of the distinct subtrees (support 1.0) comprised almost entirely of 39 genotype A3 sequences associated with a surveillance study of pediatric patients in China [50]. None of the other genotype A3 sequences outside of this subtree was isolated in China. Notably, two contemporaneous metagenomic samples isolated in Vietnam clustered with these surveillance A3 sequences. We also observed a cluster of *n* = 28 genotype A1 sequences separated by a long branch from the rest of the A1 clade, with a support value of 0.984. Sequences in this cluster were isolated in a broad range of countries, predominated by samples from India (*n* = 15 [51]) and Sri Lanka (*n* = 3). Genotype frequencies varied substantially among countries (Figure 1A). For example, PeV-A3 accounted for 81.6% of sequences in Japan (474/581), whereas the Netherlands contained substantial proportions of both PeV-A1 (*n* = 168; 51.4%) and PeV-A3 (*n* = 106; 32.4%). The broadest geographic distributions were observed for genotypes PeV-A1 (24 countries), PeV-A3 (23 countries), and PeV-A6 (19 countries), whereas several less common genotypes were detected in only a few countries.

Genotype annotations and imputations were significantly clustered with respect to the genetic distances between VP1 sequences (PERMANOVA *R*^2^ = 0.847, *P* < 0.001), which we visualized using principal coordinates analysis and hierarchical clustering (Supplementary Figure S2A, B). After adjusting for differences in sample size, we observed substantially lower genetic variation among genotype A3 sequences than the other genotypes (Supplementary Figure S2C, D). This implies that genotype A3 sequences tended to be sampled in the context of localized outbreaks. We also observed substantially negative Tajima’s D values consistent with population expansion for genotypes A3, A6, A8 and A13 (Supplementary Figure S2E). Indeed, the majority (50%) of A3 sequences in our dataset were sampled in Japan, where there have been recurrent outbreaks of PeV-A3 [21].

The 75 VP1 sequences recovered from metagenomic datasets were distributed throughout the phylogeny in association with nine different genotypes (Figure 2). A majority (71%) of these reconstructed sequences were classified as genotype A1 (Table 1). Given the frequency of genotype A3 among the GenBank sequences (58%), there was a significantly lower fraction of metagenome-derived sequences associated with genotype A3 (8%) than expected by chance (cumulative binomial probability *P* = 2.2 × 10^−18^). In contrast, the number of reconstructed sequences assigned to genotype A2 (*n* = 4) was significantly greater than expected by chance (0.56% of GenBank sequences; inverse cumulative *P* = 6.61 × 10^−5^).

### Timing and phylogeographic structure

PeV-A1 and PeV-A3 were selected for subsequent phylogeographic analyzes because they were the most extensively sampled genotypes and had broad geographic representation. The initial datasets comprised 378 PeV-A1 and 946 PeV-A3 sequences. Following time-location downsampling to mitigate sampling bias and the effect of tree size on convergence to the posterior distribution, 207 PeV-A1 and 389 PeV-A3 sequences remained. Subsequent geographic filtering excluded two PeV-A1 sequences from South Asia and three PeV-A3 sequences from South America (*n* = 1) and Southeast Asia (*n* = 2), respectively; low numbers for these regions precluded accurate estimation of migration rates. The final phylogeographic datasets comprised 205 PeV-A1 sequences sampled between 1999 and 2023 and 386 PeV-A3 sequences sampled between 1983 and 2023.

Preliminary root-to-tip regression analyses indicated sufficient support for a molecular clock in these datasets. We ran replicate BEAST chain samples to analyze the posterior distribution under a relaxed molecular clock model for each genotype. The posterior sample of PeV-A1 substitution rates had a mean of 2.83 × 10^−3^ substitutions/site/year (95% HPD: 2.69 − 2.97 × 10^−3^), with a mean coefficient of variation of 0.330 (95% HPD: 0.224 − 0.439). Similarly, the substitution rate for genotype A3 had a posterior mean of 2.70 × 10^−3^ substitutions/site/year (95% HPD: 2.35 − 3.06 × 10^−3^) and a mean coefficient of variation of 1.16 (95% HPD: 0.93 − 1.42), indicating greater among-branch rate heterogeneity compared to genotype A1.

All model parameters showed adequate mixing for PeV-A1 as quantified by effective sample sizes (ESS) well in excess of 200. On the other hand, we observed low ESS associated with root heights among replicate chains for PeV-A3 (range 38 to 106). The posterior traces for this parameter were consistent with sampling from a rugged distribution with multiple peaks that are difficult to traverse between, with a major peak at about 1980 and a minor peak ranging from 1950 to 1975. Combining replicate chains for this genotype conferred a root height ESS of 260. The posterior median age for the root of time-scaled PeV-A1 phylogenies was 1974.0 (95% HPD: 1965.1 − 1980.6; Figure 3A), whereas root ages were slightly more recent for PeV-A3 (median 1979.2, 95% HPD: 1971.4 − 1983.0; Figure 3B). We note that the posterior distribution for root age for PeV-A3 was truncated at the upper limit of 1983, the sample collection date of the oldest sequence in this dataset, whereas the same distribution for PeV-A1 assumed a more conventional bell shape.

**Figure 3:**
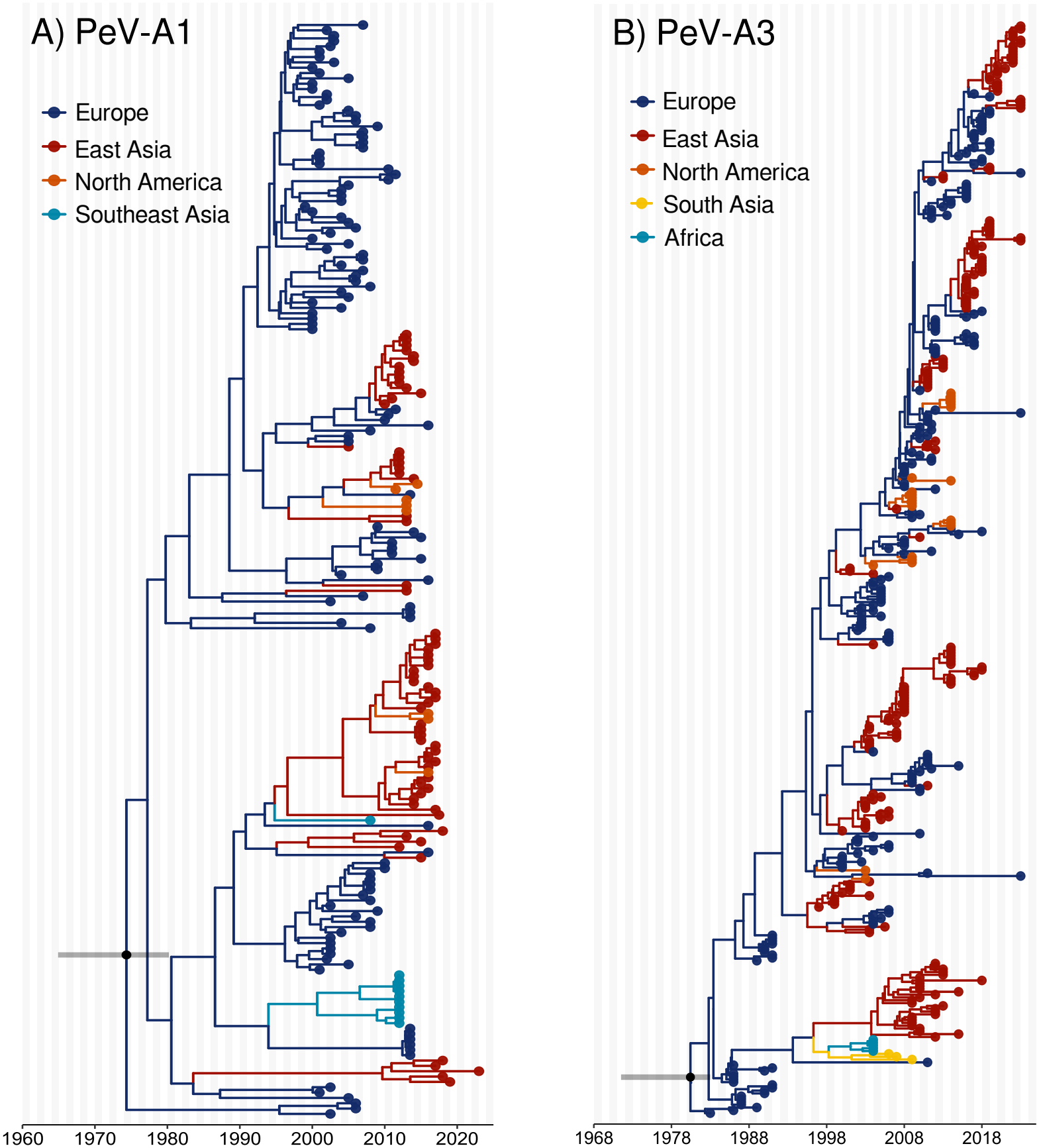
Time-scaled maximum clade credibility (MCC) phylogenies of Parechovirus A genotypes PeV-A1 and PeV-A3. (A) PeV-A1 phylogeny comprising 205 sequences from four geographic regions. (B) PeV-A3 phylogeny comprising 386 sequences from five geographic regions. Branch colors indicate inferred geographic states. The estimated time to the most recent common ancestor (tMRCA) and its 95% highest posterior density (HPD) interval are shown for each genotype. The MCC trees summarize the posterior phylogenetic distributions and do not display the full uncertainty in ancestral geographic-state reconstruction.

Treating geographic regions as discrete traits, we used ancestral state reconstruction to estimate the posterior probabilities for these regions at every node of the trees from our posterior sample. Europe had the highest posterior probability at the root of the phylogenies for both genotypes A1 (0.994) and A3 (0.985). This analysis also yielded estimates of migration rates between regions over time. Using the standard Bayes factor approach, we found significant support for three of the 12 possible directional migration rates between four regions for PeV-A1 (Figure 4A; Table 2). East Asia → North America and Europe → East Asia were included in effectively every posterior sample (*p* = 1.00), reaching the Bayes factor resolution ceiling of 40,506. Europe → Southeast Asia was also strongly supported (*p* = 0.965, BF = 81.6). For PeV-A3, five of the 20 possible directed transitions were supported (Figure 4B; Table 2). Europe → East Asia and Europe → North America reached the Bayes factor resolution ceiling of 54,008. These were followed by South Asia → Africa (BF = 18.6), East Asia → Europe (BF = 7.1), and Europe → South Asia (BF = 3.3). The posterior mean number of non-zero rates was 6.4 out of 12 for PeV-A1 and 7.4 out of 20 for PeV-A3. Supported geographic transitions are shown in Figure 4A, B, and their standard and sampling-adjusted Bayes factor support is reported in Table 2.

**Figure 4:**
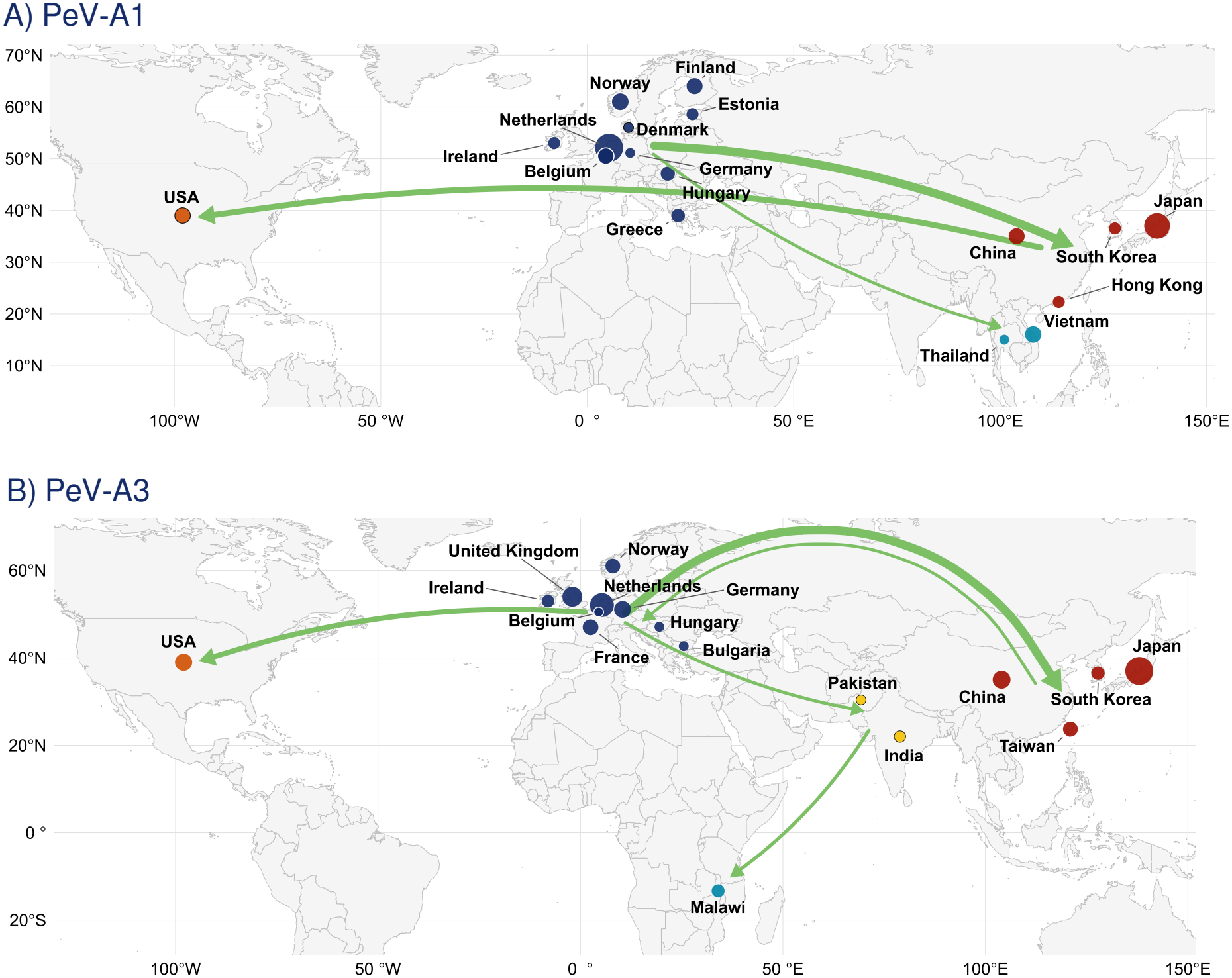
Geographic patterns of PeV-A migration inferred from Bayesian phylogeographic analyses. (A) Inferred migration routes for PeV-A1. (B) Inferred migration routes for PeV-A3. Arrows indicate the direction of migration routes supported by the standard Bayes factor analysis, with arrow width proportional to the posterior mean migration rate. Circles indicate sampling locations, with their sizes proportional to the number of sequences sampled per country. Sampling-adjusted Bayes factor support is reported in Table 2.

**Table 2:** Standard and sampling-adjusted Bayes factor support for region-to-region migration rates in PeV-A1 and PeV-A3. Routes supported by either the standard or sampling-adjusted analysis are shown. *p* is the posterior indicator inclusion probability from the standard BSSVS analysis, and *p*^emp^ is the inclusion probability under tip-state randomization. Adjusted support was classified as positive (BF_adj_ ≥ 3), strong (≥ 20), or very strong (≥ 150). ^†^Bayes factor at the resolution ceiling of the chain, calculated as (*N* − 1)(1 − *q*)/*q* (40,506 for PeV-A1 and 54,008 for PeV-A3).

| Genotype | From | To | *p* | BF | *p*<sup>emp</sup> | BF<sub>adj</sub> | Adjusted support |
|---|---|---|---|---|---|---|---|
| PeV-A1 | East Asia | North America | 1.000 | 40506<sup>†</sup> | 0.492 | 13 943.1 | very strong |
|  | Europe | East Asia | 1.000 | 40506<sup>†</sup> | 1.000 | 1.0 | none |
|  | Europe | Southeast Asia | 0.965 | 81.6 | 0.968 | 0.9 | none |
| PeV-A3 | Europe | East Asia | 1.000 | 54008<sup>†</sup> | 1.000 | 1.0 | none |
|  | Europe | North America | 1.000 | 54008<sup>†</sup> | 0.918 | 1212.9 | very strong |
|  | South Asia | Africa | 0.823 | 18.6 | 0.264 | 13.0 | positive |
|  | East Asia | Europe | 0.639 | 7.1 | 1.000 | 0.0001 | none |
|  | Europe | South Asia | 0.452 | 3.3 | 0.512 | 0.8 | none |
|  | Africa | South Asia | 0.344 | 2.1 | 0.066 | 7.5 | positive |

### Sampling-adjusted support

Accounting for geographic tip-sampling imbalance substantially altered the support for several inferred migration routes (Table 2). The sampling-adjusted Bayes factor (BF_adj_) compares the posterior odds of including a migration rate with those obtained under a null model in which geographic tip locations are randomized. The empirical inclusion probability (*p*^emp^) represents the proportion of posterior samples in which a transition is included under this randomized-tip model. Thus, a route may receive strong support in the standard analysis but lose support after adjustment if it is also frequently inferred under the null model.

For PeV-A1, only one of the three routes supported by the standard analysis retained support after adjustment. East Asia → North America showed very strong adjusted support (BF_adj_ = 13,943.1), despite being included in 49.2% of the randomized-tip posterior samples (*p*^emp^ = 0.492). In contrast, both Europe-origin routes lost support. Europe → East Asia decreased to BF_adj_ = 1.0 (*p*^emp^ = 1.000), while Europe → Southeast Asia decreased to BF_adj_= 0.9 (*p*^emp^ = 0.968). These results indicate that the posterior inclusion odds for these transitions were not appreciably greater than those obtained under the randomized-tip null model.

For PeV-A3, three routes retained or gained support after adjustment. Europe → North America showed very strong adjusted support (BF_adj_ = 1,212.9), although the transition was also frequently included under tip randomization (*p*^emp^ = 0.918). South Asia → Africa retained positive support (BF_adj_ = 13.0; *p*^emp^ = 0.264). The reciprocal Africa → South Asia transition gained support after adjustment, increasing from a standard BF of 2.1 to an adjusted BF of 7.5. This transition was included in 34.4% of the original posterior samples but only 6.6% of the randomized-tip posterior samples (*p*^emp^ = 0.066). Conversely, Europe → East Asia and East Asia → Europe lost support after adjustment (Table 2). Both transitions were included in every posterior sample of the randomized-tip analysis (*p*^emp^ = 1.00). Europe → South Asia also lost support (BF_adj_ = 0.8).

Across both genotypes, Europe → East Asia reached the maximum standard Bayes factor permitted by the finite posterior sample but showed no additional support relative to the randomized-tip null model. More generally, several transitions originating in the most heavily sampled regions lost support after adjustment. In contrast, the routes retaining adjusted support included East Asia → North America, Europe → North America, and the reciprocal transitions between South Asia and Africa. These findings suggest that geographic sampling imbalance can substantially influence the inferred support for migration routes, even when standard Bayes factors indicate strong evidence.

## Discussion

In this study, we investigated the genetic diversity and phylogeographic patterns of all publicly available PeV-A sequences, augmented with new sequences recovered from human gut metagenome samples. We found substantial regional variation in the relative frequencies of PeV-A genotypes. Consistent with previous epidemiological studies, PeV-A1 and PeV-A3 were the most common genotypes by a large margin [12, 19, 22]. The predominance of these genotypes, however, could be associated with inadequate surveillance in countries where other genotypes are more prevalent. Indeed, sampling was far from uniform: approximately 73% of the PeV-A sequences represented only five countries, with more than half from Japan and the Netherlands [21, 52–54].

Our phylogenetic analyses focused on the VP1 coding region, a widely used molecular marker for PeV-A genotyping. Although whole-genome sequences provide additional evolutionary information, their phylogenetic analysis requires careful assessment of recombination, as different genomic regions may have distinct evolutionary histories [55]. Nonetheless, approximately 85% of the variance in pairwise genetic distances of the VP1 sequence was structured by genotype, indicating its suitability as a molecular marker for genotyping this virus. Extremely low levels of genetic diversity were observed for PeV-A3 (*π* ≈ 0.05). This is in agreement with prior studies that suggested a combination of lack of recombination and recent evolutionary emergence as the underlying reasons for PeV-A3’s low diversity [7, 12]. Functional and structural constraints resulting from negative (purifying) selection are well documented in the case of picornavirus capsids [23, 56, 57]. Variations in nucleotide diversity observed across different PeV-A genotypes could also be explained by population demographics and sampling levels. Tajima’s *D* was negative for several genotypes, indicating the presence of low-frequency polymorphisms that may have been caused by recent population expansions. However, the relatively sparse coverage of PeV-A samples, both geographically and temporally, limits the capacity for these statistics to resolve the role of selection on the evolution of this virus.

Despite differences in genetic diversity, PeV-A1 and PeV-A3 exhibited similar substitution rates; we estimated 2.83×10^−3^ and 2.70×10^−3^ substitutions/site/year for PeV-A1 and PeV-A3, respectively, which are similar to the rate reported by Faria *et al.* across multiple genotypes (2.79 × 10^−3^ substitutions/site/year) [23]. Previous phylogenetic analyses distinguished two divergent lineages within PeV-A1 (PeV-A1a and PeV-A1b), supported by phylogenies inferred from recombination-free genomic regions, with estimated tMRCAs for Brazilian strains of 1879 (1835–1920) and 1955 (1924–1977), respectively [58]. Our tMRCA estimate for PeV-A1 (1974.0, 95% HPD: 1965.1–1980.6) is more recent than those for both sublineages, but falls within the range reported for PeV-A1b. Furthermore, our global tMRCA estimate for PeV-A3 (1979.2, 95% HPD: 1971.4–1983.0) is earlier than previously reported regional estimates for Japan (1991, 95% HPD: 1988-1994) [21] and Western Europe (1987, 95% HPD: 1980-1992) [59]. These differences are consistent with the temporal and geographic composition of the respective datasets.

Phylogeographic analyses of PeV-A1 and PeV-A3 suggest Europe is the predominant origin of many inferred geographic transitions. PeV-A3 was implicated in more transitions compared to PeV-A1 in standard BSSVS analysis. Intercontinental dissemination has also been reconstructed in other members of Picornaviridae. For example, phylogeographic studies on other enteroviruses including EV-A71 and coxsackievirus A16 (CV-A16) have reconstructed the migration and circulation of different genetic lineages across different geographical regions, including Europe and Asia [60, 61].

Enterovirus D68 (EV-D68) has also been shown to undergo multiple geographic introductions and to spread across regions worldwide [62, 63]. While these results provide examples of the geographic distribution of other enteroviruses, they may not necessarily extend to the dispersal of PeV-As.

There is substantial variation among European countries in the molecular surveillance of parechovirus infections. Phylogenetic analyses of PeV-A3 have historically demonstrated localized transmission within individual European countries [22]. However, there is currently no evidence that specific lineages have become established in any of these countries. It remains unclear whether Europe is a major reservoir of global PeV-A infections or simply an area with more intensive surveillance and research. PeV-A1 sequences were more common in Europe (58%) than in other regions, whereas PeV-A3 sequences were slightly more common in East Asia (50%) and Europe (42%). Several transitions were not supported after adjustment in these oversampled areas. However, for both genotypes, the Europe-to-East Asia transition had the highest Bayes factor and was consistently sampled in all posterior draws under randomized tip assignments, resulting in an adjusted Bayes factor of ∼1. Therefore, its conventional support did not appear to differ substantially from that generated by the sampling-based null model.

This result is consistent with that of Gámbaro *et al.* [46], who demonstrated through simulations that, in conventional BSSVS analyses, geographic sampling imbalances can generate false positives for migration routes. Sampling-adjusted Bayes factors reduced false positives but also decreased sensitivity in some sampling scenarios. In our analysis, the opposite pattern was observed in the transition between Africa and South Asia (PeV-A3), which was supported only after adjustment (BF = 7.5). This transition was present in 34.4% of posterior samples in the observed geographic assignments and in 6.6% of posterior samples in the random assignments, providing stronger support than expected given the data’s geographic composition.

After adjustment, only the East Asian–North American transition was supported in PeV-A1, whereas the Europe–North American and South Asian–Africa transitions were retained in PeV-A3. However, these results should be interpreted with caution, as the sequences were obtained from a public database and are not uniformly distributed geographically or temporally. Previous studies have shown that geographically biased sampling affects estimates of ancestral locations and population migrations in discrete phylogeographic analysis [46, 64]. In particular, Africa and South Asia were represented by only 5 and 3 PeV-A3 sequences, respectively, limiting the reliability of phylogeographic inferences for these regions. Finally, the adjusted Bayes factors are based on a limited number of subsequent samples when inclusion probabilities are close to zero or one. The adjusted Bayes factor approaches one when observed and random inclusion probabilities are numerically equal; in this case, the transition cannot be distinguished from the null model (Table 2). Our understanding of the historical emergence and spread of PeV-A genotypes is limited by the geographically and temporally sparse and uneven sampling of these viruses. These issues even affect viruses for which we have generated thousands or millions of sequences, such as influenza A virus, HIV-1, and SARS-CoV-2 [65, 66]. Metagenomic samples represent a relatively untapped resource for phylogeographic studies of infectious diseases. A useful characteristic of these samples is that they are usually collected for an unrelated purpose, such as characterizing the gut microbiota of patients with a common diagnosis. While they are unlikely to be a truly random sample of the circulating virus population, metagenomic samples may help mitigate sampling biases caused by the concentrated sampling of localized outbreaks [67]. Of course, these data come with their own limitations. Accurately assembling viral sequences from metagenomic reads is not trivial. Metagenomic samples from human subjects tend to be obtained from non-invasive samples (*e.g.*, oral, gastrointestinal, epidermal) where the pathogen of interest may have a low abundance. Compared to bulk sequences, we have found that published metagenomic samples are substantially less consistently annotated with sample collection metadata, *e.g.*, country and date of sampling. Given the higher cost of metagenomic experiments, global disparities in molecular surveillance can remain unaddressed, and may even be exacerbated. Despite these limitations, we propose that metagenomic samples represent a significant underutilized resource for understanding the spread of viruses, especially faecal-oral viruses that are relatively poorly sampled like parechovirus A.

## Author contributions

Conceptualization: H.G.C-S. and A.F.Y.P.; Methodology: H.G.C-S., L.D., A.F.Y.P.; Formal analysis: H.G.C-S. and L.D.; Investigation: H.G.C-S. and L.D.; Data curation: H.G.C-S.; Visualization: H.G.C-S., L.D. and A.F.Y.P.; Writing – original draft: H.G.C-S., L.D., A.F.Y.P.; Writing – review & editing: H.G.C-S., L.D. and A.F.Y.P.; Supervision: A.F.Y.P. All authors read and approved the final manuscript.

## Data availability

All nucleotide sequences analyzed in this study are publicly available through the NCBI GenBank and Sequence Read Archive (SRA) databases. Accession numbers and associated metadata are provided in the Supplementary Materials.

## Supplementary Figures

**Figure S1:**
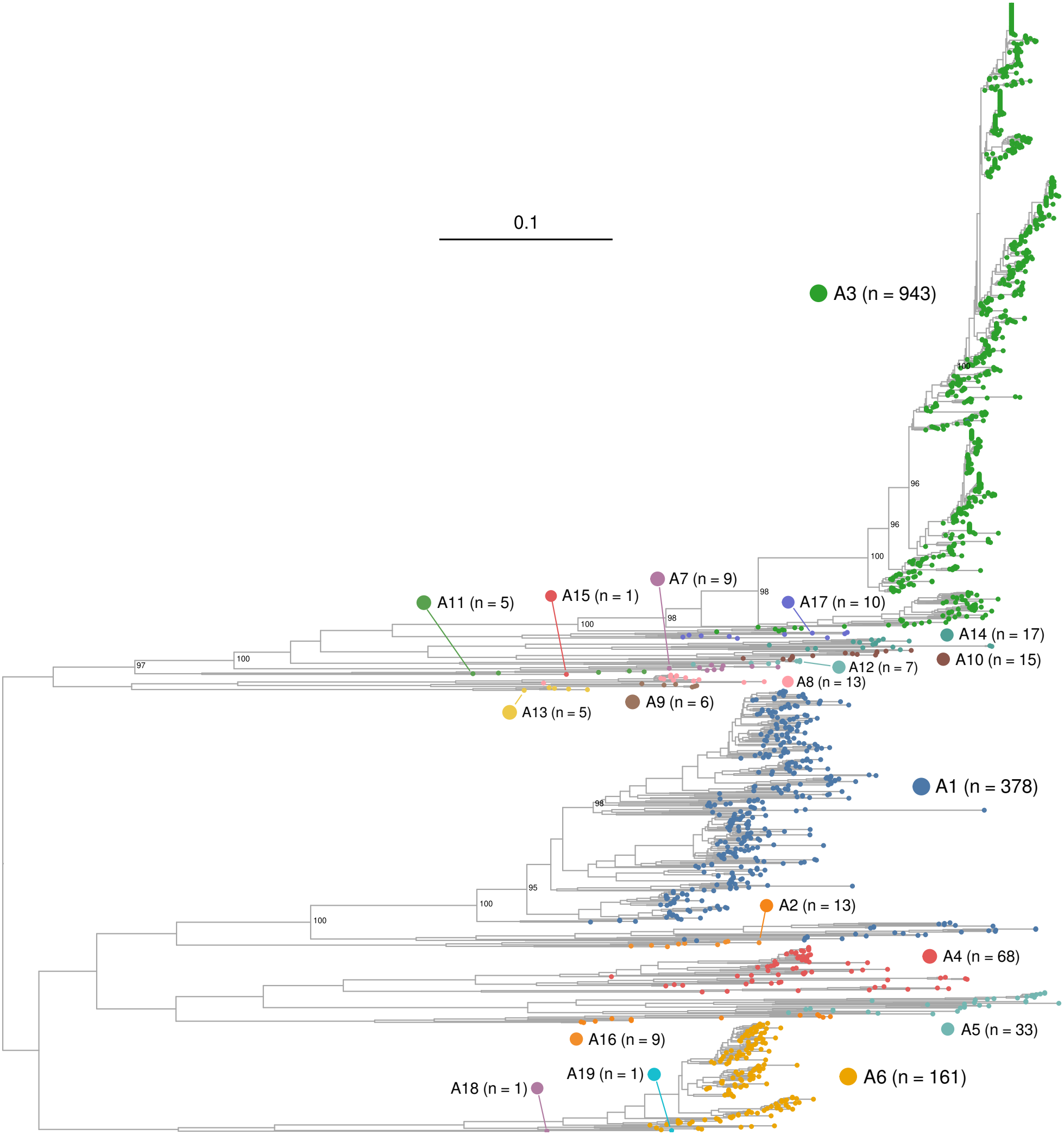
Figure S1. Maximum-likelihood phylogenetic tree of Parechovirus A (PeV-A) based on VP1 nucleotide sequences. The tree includes sequences of PeV-A genotypes 1–19. Colored tip points indicate genotype assignments, as shown in the legend. Numbers at selected internal nodes represent bootstrap support values. The tree was midpoint-rooted.

**Figure S2:**
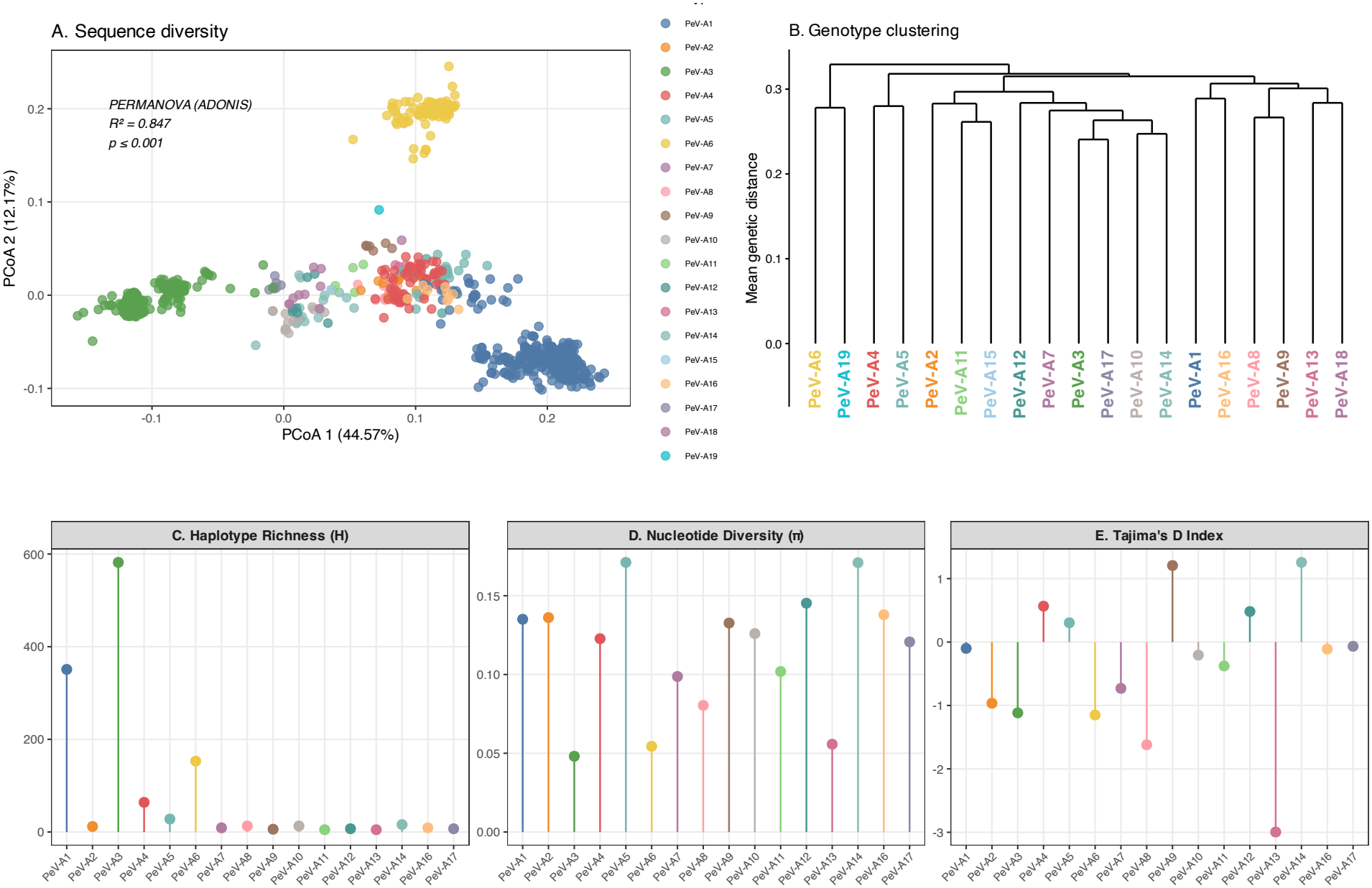
Genetic diversity of PeV-A VP1 sequences. (A) Principal Coordinates Analysis (PCoA) of pairwise genetic distances among VP1 sequences, with colors representing PeV-A genotypes. (B) Hierarchical clustering of PeV-A genotypes based on mean pairwise genetic distances. (C) Number of unique VP1 haplotypes for each genotype. (D) Nucleotide diversity (*π*) by genotype. (E) Tajima’s *D* by genotype.

## Supplementary Tables

**Table S1:** Geographic origin, sampling dates, and clinical characteristics of the samples. *nreads*: number of paired-end reads. *coverage*: Percentage of genome coverage at a minimum depth of 20 reads. *depth*: Mean read depth. *coldate*: Date of sample collection. In cases where only a range of dates was reported, we used the midpoint date.

| accno | nreads | mapped | coverage | depth | tracking | country | coldate | comments |
|---|---|---|---|---|---|---|---|---|
| SRR10672866 | 9826097 | 263059 | 100 | 27143.2 | Retained | Mexico | 2015-01-01 | stool, 5 month old infant |
| SRR10672868 | 7153540 | 406 | 11.6 | 29.6 | Failed QC | Mexico | 2015-01-01 | healthy female infant, 3 months old |
| SRR12170323 | 7569442 | 193705 | 100 | 35443.7 | Retained | Bangladesh | 2013-2014 | Infant stool; OPV-associated virome study |
| SRR12825692 | 348389 | 60835 | 100 | 13938.1 | Retained | China | Sep 2017 | feces sample from child with atopic dermatitis |
| SRR13508142 | 2102351 | 43916 | 98.5 | 8569 | Failed QC | Belgium | 2013-2017 | BaBel S005-105, 216 days old |
| SRR13508143 | 2803904 | 100834 | 98.5 | 20279 | Failed QC | Belgium | 2013-2017 | BaBel S005-101, 212 days old |
| SRR13508178 | 1571362 | 155493 | 100 | 30035.1 | Failed QC | Belgium | 2013-2017 | BaBel S004-134, 180 days old |
| SRR13508180 | 1638456 | 8526 | 99.7 | 1673.1 | Retained | Belgium | 2013-2017 | BaBel S004-122, 163 days old |
| SRR13508181 | 1823215 | 82390 | 100 | 15833.2 | Retained | Belgium | 2013-2017 | BaBel S004-121, 161 days old |
| SRR13508182 | 1718551 | 103253 | 100 | 20733.7 | Retained | Belgium | 2013-2017 | BaBel S004-117, 156 days old |
| SRR13508183 | 2033941 | 25434 | 100 | 4859.64 | Retained | Belgium | 2013-2017 | BaBel S004-116, 155 days old |
| SRR13508184 | 2345910 | 90409 | 99.8 | 17291.7 | Retained | Belgium | 2013-2017 | BaBel S004-114, 152 days old |
| SRR13508212 | 2773109 | 2489 | 99.4 | 589.2 | Retained | Belgium | 2013-2017 | BaBel S003-195, 368 days old |
| SRR13508220 | 2232532 | 35408 | 97.1 | 5915.9 | Failed QC | Belgium | 2013-2017 | BaBel S011, 303 days old |
| SRR13508288 | 1930484 | 94922 | 99.7 | 19151.2 | Retained | Belgium | 2013-2017 | BaBel S003-142, 293 days old |
| SRR13508302 | 1624645 | 4119 | 100 | 912.6 | Failed QC | Belgium | 2013-2017 | BaBel S003-142, 273 days old |
| SRR13508314 | 2640001 | 41408 | 100 | 7731.6 | Retained | Belgium | 2013-2017 | BaBel S009-141, 180 days after birth. |
| SRR13508352 | 5576726 | 13978 | 96.9 | 2731.5 | Retained | Belgium | 2013-2017 | BaBel S007-129, 327 days old |
| SRR13508353 | 4042793 | 9961 | 95.3 | 1511.4 | Retained | Belgium | 2013-2017 | BaBel S007-128, 289 days old |
| SRR13508354 | 5121629 | 11143 | 94.1 | 1674.0 | Retained | Belgium | 2013-2017 | BaBel S007-125, 316 days old |
| SRR13508356 | 3641437 | 2174 | 15.4 | 121.8 | Failed QC | Belgium | 2013-2017 | Babel S007-124, 314 days old |
| SRR13508358 | 4881215 | 523999 | 100 | 106256 | Retained | Belgium | 2013-2017 | BaBel S007-118, 273 days old |
| SRR13508403 | 4891926 | 39465 | 100 | 7798.8 | Retained | Belgium | 2013-2017 | BaBel S006-131, 276 days old |
| SRR13508411 | 2745402 | 12456 | 95.0 | 1678.7 | Failed QC | Belgium | 2013-2017 | BaBel S006-84, 127 days old |
| SRR13508414 | 3649647 | 9738 | 98.7 | 1844.9 | Retained | Belgium | 2013-2017 | BaBel S006-76, 106 days old |
| SRR13508416 | 3140215 | 185080 | 100 | 35806.7 | Retained | Belgium | 2013-2017 | BaBel S006-76, 106 days old |
| SRR13508438 | 2933442 | 47479 | 100 | 10679.9 | Failed QC | Belgium | 2013-2017 | BaBel S005-167, 299 days old |
| SRR13508441 | 2247826 | 25552 | 97.8 | 5252.8 | Failed QC | Belgium | 2013-2017 | BaBel S005-108, 219 days old |
| SRR13508442 | 2354305 | 42300 | 98.5 | 8375.8 | Failed QC | Belgium | 2013-2017 | BaBel S005-106, 217 days old |
| SRR2298546 | 993123 | 5848 | 99.8 | 1077.5 | Retained | Finland | 2002-04-16 | stool virome, female child |
| SRR2298566 | 616997 | 2420 | 100 | 413.2 | Retained | Finland | 2000-08-14 | stool virome, female child |
| SRR2298573 | 891936 | 125193 | 100 | 21016.2 | Retained | Finland | 2001-08-28 | stool virome, male child |
| SRR2298578 | 1037137 | 10625 | 99.4 | 2034.4 | Retained | Finland | 2000-08-23 | stool virome, female child |
| SRR5597402 | 913263 | 9635 | 100 | 2470.4 | Retained | Finland | 2008-2013 | 356 days old |
| SRR5597424 | 519330 | 9488 | 100 | 2974.8 | Retained | Finland | 2008-2013 | 266 days old |
| SRR5597425 | 919304 | 2217 | 100 | 692.7 | Retained | Finland | 2008-2013 | 241 days old |
| SRR5621383 | 363266 | 7279 | 100 | 1554.7 | Retained | Estonia | 2008-2013 |  |
| SRR5621415 | 438893 | 83866 | 100 | 21276.2 | Retained | Estonia | 2008-2013 |  |
| SRR5871883 | 111521 | 2710 | 100 | 496.7 | Retained | USA | 2011.5 |  |
| SRR5872007 | 342380 | 17790 | 100 | 3124.7 | Retained | USA | 2011.5 |  |
| SRR6760472 | 101880412 | 266 | 99.7 | 44.8 | Retained | UK | 2011 | clinical trial initiated November 2011 in Oxford, England |
| SRR7285958 | 3612710 | 7580 | 100 | 1983.8 | Excess Y | China | unknown | <6 years |
| ERR1300988 | 1205250 | 172 | 74.2 | 35.4 | Retained | Vietnam | 2012-2017 |  |
| ERR1301064 | 1239800 | 207 | 73.9 | 43.0 | Retained | Vietnam | 2012-2017 |  |
| ERR1301369 | 2108284 | 8920 | 63.8 | 2365.6 | Failed QC | Vietnam | 2012-2017 |  |
| ERR1301419 | 2208922 | 9517 | 63.8 | 2539.6 | Failed QC | Vietnam | 2012-2017 |  |
| ERR1301627 | 1390467 | 4091 | 86.6 | 905.6 | Retained | Vietnam | 2012-2017 |  |
| ERR1301703 | 1390977 | 3790 | 83.9 | 845.5 | Failed QC | Vietnam | 2012-2017 |  |
| ERR1301773 | 2045643 | 5426 | 100 | 1141.6 | Retained | Vietnam | 2012-2017 |  |
| ERR1301787 | 1992275 | 924 | 100 | 227.1 | Retained | Vietnam | 2012-2017 |  |
| ERR1301872 | 1970181 | 1002 | 99.4 | 235.6 | Retained | Vietnam | 2012-2017 |  |
| ERR2030079 | 2458196 | 458 | 100 | 101.8 | Excess Y | Vietnam | 2012-2017 |  |
| ERR2030150 | 2395213 | 352 | 97.7 | 74.3 | Failed QC | Vietnam | 2012-2017 |  |
| ERR2718574 | 1422071 | 2430 | 85.0 | 590.7 | Retained | Vietnam | 2012-2017 |  |
| ERR2718575 | 1492326 | 2512 | 84.8 | 614.2 | Retained | Vietnam | 2012-2017 |  |
| ERR3178142 | 1422071 | 2430 | 85.0 | 590.7 | Retained | Vietnam | 2012-2017 |  |
| ERR3178153 | 1492326 | 2512 | 84.8 | 614.2 | Retained | Vietnam | 2012-2017 |  |
| ERR3178967 | 4287620 | 788 | 99.8 | 205.9 | Retained | Vietnam | 2012-2017 |  |
| ERR3178974 | 33741 | 1581 | 99.8 | 388.6 | Failed QC | Vietnam | 2012-2017 |  |
| ERR3179062 | 4344245 | 741 | 99.8 | 195.8 | Failed QC | Vietnam | 2012-2017 |  |
| ERR3179069 | 34484 | 1661 | 100 | 404.2 | Retained | Vietnam | 2012-2017 |  |
| ERR3179116 | 161188 | 804 | 99.8 | 248.4 | Retained | Vietnam | 2012-2017 |  |
| ERR976828 | 5929860 | 964393 | 100 | 152734 | Removed | UK | 2015 | artificial mixture of 25 known viruses |
| ERR1300960 | 1512513 | 14091 | 99.97 | 332.8 | Retained | Vietnam | 2012-2017 |  |
| ERR1301035 | 1556279 | 14336 | 99.9 | 343.2 | Retained | Vietnam | 2012-2017 |  |
| ERR1301858 | 2019526 | 52810 | 100 | 1162.0 | Retained | Vietnam | 2012-2017 |  |
| ERR2029952 | 65926 | 20120 | 100 | 357.2 | Retained | Vietnam | 2012-2017 |  |
| ERR2029985 | 7304242 | 8781 | 82.1 | 63.9 | Retained | Vietnam | 2012-2017 |  |
| ERR2030025 | 66121 | 19400 | 99.96 | 342.3 | Retained | Vietnam | 2012-2017 |  |
| ERR2030058 | 7169324 | 8924 | 83.0 | 64.4 | Retained | Vietnam | 2012-2017 |  |
| ERR2217799 | 62358 | 4389 | 75.8 | 101.6 | Excess N | Vietnam | 2012-2017 |  |
| ERR2217894 | 62892 | 4669 | 90.2 | 107.0 | Excess N | Vietnam | 2012-2017 |  |
| mee2 ERR3178446 | 5393075 | 2897 | 81.4 | 61.6 | Retained | Vietnam | 2012-2017 |  |
| ERR3178541 | 5280088 | 2937 | 81.3 | 62.1 | Retained | Vietnam | 2012-2017 |  |
| ERR3179021 | 158512 | 7677 | 97.8 | 190.8 | Retained | Vietnam | 2012-2017 |  |
| SRR10387623 | 291565 | 33929 | 99.6 | 982.9 | Failed QC | China | 2018-09/2018-12 | feces and blood and oral swab |
| SRR11194550 | 999602 | 1532 | 85.5 | 18.9 | Failed QC | Ethiopia | 2018-12-19 | 1 year |
| SRR12105449 | 3958591 | 6606 | 99.7 | 91.7 | Retained | Singapore | 2011 | infant between 3 weeks and 12 months |
| SRR12105450 | 4634701 | 7565 | 99.7 | 105.0 | Retained | Singapore | 2011 | infant between 3 weeks and 12 months |
| SRR12820469 | 36765534 | 278386 | 57.7 | 1629.4 | Failed QC | Pakistan | 2016-2019 | 22.1 months |
| SRR13508163 | 1832458 | 155679 | 100 | 3176.8 | Retained | Belgium | 2013-2017 | Babel: S003-60, 66 days old |
| SRR13508177 | 2137016 | 4733 | 63.4 | 79.5 | Failed QC | Belgium | 2013-2017 | Babel: S004-153, 209 days old |
| SRR13508179 | 2016157 | 439071 | 96.5 | 8106.1 | Retained | Belgium | 2013-2017 | S004-124, 168 days old |
| SRR13508187 | 2267708 | 20825 | 93.8 | 381.4 | Retained | Belgium | 2013-2017 | S004-112, 141 days old |
| SRR13508266 | 2271734 | 19447 | 94.6 | 363.6 | Retained | Belgium | 2013-2017 | S003-164, 306 days old |
| SRR13508303 | 2588172 | 8558 | 98.6 | 169.8 | Retained | Belgium | 2013-2017 | S009-269, 269 days old |
| SRR13508413 | 3592871 | 88143 | 82.7 | 1494.7 | Retained | Belgium | 2013-2017 | Babel: S006-78, 112 days old |
| SRR13508415 | 3270093 | 23914 | 49.6 | 349.8 | Failed QC | Belgium | 2013-2017 | Babel: S006-74, 102 days old |
| SRR13508417 | 2387546 | 34717 | 56.5 | 551.1 | Failed QC | Belgium | 2013-2017 | Babel: S006-66, 90 days old |
| SRR1534017 | 7254379 | 216212 | 100 | 2980.8 | Retained | USA | 2013 |  |
| SRR1534093 | 7015060 | 4323 | 61.8 | 34.7 | Failed QC | USA | 2013 |  |
| SRR1538460 | 7130051 | 213616 | 100 | 2945.9 | Retained | USA | 2013 |  |
| SRR1538539 | 7441975 | 221663 | 100 | 3053.7 | Retained | USA | 2013 |  |
| SRR1538614 | 7177864 | 4541 | 60.99 | 37.2 | Failed QC | USA | 2013 |  |
| SRR1538683 | 7063629 | 4230 | 58.8 | 34.8 | Failed QC | USA | 2013 |  |
| SRR1582399 | 591365 | 36000 | 53.1 | 219.3 | Failed QC | USA | 2013 |  |
| SRR1714192 | 1275000 | 297698 | 100 | 7469.2 | Retained | USA | 1990 |  |
| SRR21195639 | 291565 | 33929 | 99.6 | 982.9 | Failed QC | China | 2018-09/2018-12 | newborn and children under 5 years of age |
| SRR5295650 | 5996746 | 33711 | 100 | 1396.0 | Retained | Taiwan | 2010 |  |
| SRR6287078 | 591495 | 565439 | 100 | 16465.2 | Retained | Venezuela | 2015 | average age of 3 and 4 years |
| SRR6928691 | 35769458 | 672040 | 92.6 | 4177.5 | Retained | China | 2016-10-17 |  |
| SRR6928692 | 40065092 | 285196 | 88.4 | 1709.2 | Excess N | China | 2016-10-23 | Seven months |
| SRR7285957 | 1617488 | 8978 | 96.6 | 220.1 | Retained | China | 2015 | <6 years |
| SRR7892486 | 3354285 | 28702 | 100 | 500.3 | Retained | Cameroon | 2014 |  |
| SRR8404008 | 716780 | 2060 | 100 | 44.1 | Retained | United Kingdom | 2016-01-11 |  |
| SRR851281 | 21981737 | 16237 | 85.2 | 135.5 | Excess N | unknown | unknown |  |
| SRR8652976 | 346350 | 61479 | 99.9 | 892.8 | Retained | USA | 2015-09-28 | Four months |
| SRR8652981 | 4902463 | 3095480 | 94.2 | 44208.4 | Retained | USA | 2015-10-20 | Four months |
| SRR8653057 | 5222574 | 15917 | 55.0 | 234.0 | Failed QC | USA | 2015-11-15 | Four months |
| SRR8653096 | 288723 | 39759 | 100 | 548.7 | Retained | USA | 2015-08-19 |  |
| SRR8729124 | 1894123 | 62419 | 100 | 811.9 | Removed | United Kingdom | 2014 | Artificial mixture |
| SRR8729125 | 1788446 | 120707 | 100 | 1620.2 | Removed | United Kingdom | 2014 | Artificial mixture |
| SRR9899373 | 291565 | 33929 | 99.6 | 982.9 | Failed QC | China | 2016 |  |
| SRR9899374 | 163532 | 7006 | 94.1 | 169.4 | Retained | China | 2016 |  |

**Table S2:** Imputation of PeV-A genotypes for sequences lacking genotype annotations or reclassified after phylogenetic analysis, displayed in three columns. *accno*: NCBI Genbank or Sequence Read Archive (SRA) accession number. *orig*: If available, the original PeV-A genotype annotation associated with the sequence record. *geno*: The genotype inferred from phylogenetic analysis.

| accno | orig | geno | accno | orig | geno | accno | orig | geno |
|---|---|---|---|---|---|---|---|---|
| AB300926 |  | A3 | ERR3178446 |  | A5 | KY931595 |  | A4 |
| AB300927 |  | A3 | ERR3178541 |  | A5 | KY931653 |  | A17 |
| AB300929 |  | A3 | ERR3179021 |  | A2 | MH339677 |  | A6 |
| AB300930 |  | A3 | ERR3179069 |  | A2 | MH599072 |  | A1 |
| AB300933 |  | A3 | ERR3179116 |  | A2 | MH599073 |  | A1 |
| AB300934 |  | A3 | EU360509 |  | A3 | MH599074 |  | A1 |
| AB300936 |  | A3 | EU360522 |  | A1 | MH599075 |  | A1 |
| AB300942 |  | A6 | EU360523 |  | A1 | MH599076 |  | A1 |
| AB300944 |  | A3 | EU360534 | A1 | A3 | MH599077 |  | A5 |
| AB300945 |  | A3 | EU360536 |  | A1 | MH599078 |  | A5 |
| AB300947 |  | A3 | EU360559 |  | A1 | MH599079 |  | A5 |
| AB300948 |  | A3 | EU360563 |  | A1 | MH599080 |  | A6 |
| AB300952 |  | A3 | EU360571 |  | A1 | MH599081 |  | A6 |
| AB300953 |  | A3 | JX103166 |  | A1 | MK861915 |  | A6 |
| AB300973 |  | A3 | KC893360 |  | A6 | MW476104 |  | A6 |
| AB300974 |  | A3 | KC893361 |  | A1 | MW476127 |  | A6 |
| AB300975 |  | A3 | KC893363 |  | A1 | MW476128 |  | A6 |
| AB300976 |  | A3 | KC893372 |  | A4 | MW476130 |  | A6 |
| AB300977 |  | A3 | KC893374 |  | A1 | MW476131 |  | A6 |
| AB300978 |  | A3 | KC893377 |  | A6 | MW476132 |  | A6 |
| AB300979 |  | A3 | KC893380 |  | A4 | MW476133 |  | A6 |
| AB300980 |  | A3 | KC893381 |  | A4 | MW476134 |  | A6 |
| AB300981 |  | A3 | KC893386 |  | A4 | MW476135 |  | A6 |
| AB300982 |  | A3 | KC893388 |  | A6 | MW476136 |  | A6 |
| AB300983 |  | A3 | KC893391 |  | A4 | ON497130 | A1 | A6 |
| AB300984 |  | A3 | KC893393 |  | A4 | OR513948 |  | A5 |
| AB300986 |  | A3 | KC893395 |  | A5 | SRR12105449 |  | A1 |
| AM234725 |  | A4 | KC893396 |  | A4 | SRR12105450 |  | A1 |
| AM234726 |  | A5 | KC893398 |  | A1 | SRR12170323 |  | A6 |
| AM234727 |  | A4 | KC893401 |  | A1 | SRR12825692 |  | A1 |
| DQ172423 |  | A1 | KC893407 |  | A1 | SRR13508163 |  | A4 |
| DQ172436 |  | A1 | KC893413 |  | A3 | SRR13508179 |  | A1 |
| DQ172442 | A1 | A3 | KC893414 | A4 | A3 | SRR13508187 |  | A1 |
| DQ172443 |  | A3 | KC893415 | A4 | A3 | SRR13508212 |  | A2 |
| DQ172445 |  | A3 | KC893417 |  | A1 | SRR13508266 |  | A1 |
| DQ172446 |  | A3 | KJ643247 |  | A1 | SRR13508413 |  | A1 |
| DQ172447 |  | A3 | KJ743687 |  | A6 | SRR1714192 |  | A3 |
| DQ172448 |  | A3 | KJ743698 | A3 | A17 | SRR2298578 |  | A1 |
| DQ172449 |  | A3 | KJ743714 |  | A1 | SRR5295650 |  | A1 |
| DQ172450 |  | A3 | KJ743717 |  | A14 | SRR6287078 |  | A14 |
| ERR1300960 |  | A1 | KJ743718 |  | A8 | SRR6928691 |  | A1 |
| ERR1301035 |  | A1 | KJ796885 |  | A1 | SRR7285957 |  | A1 |
| ERR1301627 |  | A8 | KJ796900 |  | A1 | SRR8404008 |  | A3 |
| ERR1301858 |  | A3 | KM407607 |  | A17 | SRR8652976 |  | A1 |
| ERR2029952 |  | A1 | KX011184 |  | A1 | SRR8652981 |  | A1 |
| ERR2029985 |  | A1 | KX011189 |  | A2 | SRR8653096 |  | A1 |
| ERR2030025 |  | A1 | KX011191 | A3 | A17 | SRR9899374 |  | A1 |
| ERR2030058 |  | A1 | KX011192 |  | A5 |  |  |  |

